# Revisiting phylogenetic relationships of Pycnodontiformes (Actinopterygii): New insights from Bayesian inference

**DOI:** 10.64898/2026.11.30.770182

**Authors:** Vítor P. G. Costa, Henrique L. Rieger, Tito Aureliano, Aline M. Ghilardi, Gustavo A. Ballen

**Affiliations:** Programa de Pós-Graduação em Sistemática e Evolução (PPGSE), Centro de Biociências, Universidade Federal do Rio Grande do Norte, Natal, RN, Brazil; Universidade Estadual Paulista (UNESP), Instituto de Biociências, Botucatu, Brazil; Departamento de Botânica e Zoologia, Centro de Biociências, Universidade Federal do Rio Grande do Norte, Natal, RN, Brazil; Departamento de Geologia, Universidade Federal do Rio Grande do Norte, Natal, RN, Brazil

## Abstract

Pycnodontiformes were a widespread group of actinopterygians that inhabited marine, brackish, and freshwater environments from the upper Triassic to the Eocene. Despite their extensive evolutionary history, their phylogenetic relationships remain contentious, partly due to preservational limitations and uncertainties in morphological character coding. Additionally, most previous phylogenetic analyses have relied on parsimony-based approaches. Here, reassess a morphological dataset comprising 107 characters and 42 taxa, including revised characters of the hypochordal elements and principal caudal-fin rays, and carry out Bayesian phylogenetic analyses under unpartitioned and anatomically-partitioned schemes. We also estimate divergence times and evolutionary rates. Phylogenetic analysis recovered broadly congruent topologies, with strong support for Mesturidae, Brembodontidae, and Pycnodontidae, although several relationships within the latter remain poorly resolved. Notably, the traditional tribe Pycnodontini was not recovered, with *Pycnodus apodus* instead placed as the sister to the subfamily Nursallinae.

*Palaeobalistum orbiculatum* was recovered as sister to this clade, while *Tepexichthys aranguthyorum* was placed within Proscinetinae. The genus *Turbomesodon* was recovered as paraphyletic, and *Micropycnodon kansasensis* fell outside Mesturidae. Divergence-time estimates suggest that the evolutionary history of Pycnodontiformes may extend back to the Permian–Triassic boundary, preceding their earliest unequivocal fossil occurrences. The heterogeneous rates of morphological evolution recovered across the phylogeny also suggest possible episodes of accelerated morphological change, although their association with environmental transformations remains to be tested. Our findings refine current hypotheses of Pycnodontiformes relationships and underscore the need of morphological character reassessment and alternative phylogenetic approaches for understanding the evolutionary history of the group.

## INTRODUCTION

Pycnodontiformes is a successful and prominent clade of actinopterygians with an extensive evolutionary history, with the first and last undisputed occurrences in the lower Norian and the Eocene, respectively (Capasso et al., 2026; Cawley et al., 2021; Poyato-Ariza, 2005; Tintori, 1998). They diversified widely through time, colonizing all continents except Antarctica and Oceania, occupying diverse ecological niches, and being predominantly associated with shallow marine environments (usually reef systems) (Cawley et al., 2021; Poyato-Ariza, 2005). Also, they occurred widely in some brackish and freshwater environments (Cawley & Kriwet, 2024). Their fossil record is well known for the relatively abundant dental fragments and their presence in Mesozoic and Paleogene fossil *lagerstätten* (Poyato-Ariza, 2003).

The order comprises ten families: Pycnodontidae, Gyrodontidae, Brembodontidae, Mesturidae, Macromesodontidae, Stanhopellidae, Valgarzaellidae, Coccodontidae, Gladiopycnodontidae, and Gebrayelichthyidae (Capasso, 2023b; Capasso et al., 2026; Ebert, 2019, 2026a). The last three belong to the superfamily Coccodontoidea (Cawley et al., 2026), which, alongside Stanhopellidae, is restricted to the Cenomanian of Lebanon (Capasso, 2023a; Marramà et al., 2016), with one fragmentary specimen from the Jurassic of the Democratic Republic of Congo possibly assigned to this clade (Taverne, 2019). Gyrodontidae and Macromesodontidae are monogeneric, and Stanhopellidae is monospecific. Other families, such as Serrasalmimidae and Hadrodontidae, are only described from very fragmentary material (Thurmond & Jones, 1981; Vullo et al., 2017).

Several questions remain to be addressed in the Pycnodontiformes, including their phylogenetic position among other actinopterygians. Claims vary between stem-teleosts (Nursall, 2010), outside the neopterygian crown group (Poyato-Ariza, 2015), and even Platysomiformes (Capasso & Cantrell, 2021), with the only consensus being that they are included in Neopterygii.

The first phylogenetic analyses of the order were carried out in the 1990s (Nursall, 1996), with limited taxon and character sampling. Later on, studies on Pycnodontiformes faced a major advance, with the publication of a detailed morphological character matrix (Poyato-Ariza & Wenz, 2002), which served as a base for all the subsequent phylogenetic studies (Cawley et al., 2020; Cawley & Kriwet, 2018; Ebert, 2019, 2026a, 2026b; Machado & Brito, 2006; Poyato-Ariza, 2020; Poyato-Ariza & Wenz, 2004, 2005; Vullo et al., 2017).

Despite these advances, reconstructing Pycnodontiformes evolutionary history remains challenging, largely because of the fragmentary nature of their fossil record. Unlike most teleosts, pycnodontiforms lack ossified vertebral centra, retaining a persistent notochord associated with ossified neural and haemal arches (Kriwet, 2005; Poyato-Ariza & Wenz, 2002). This distinctive skeletal organization, together with depositional bias, contributes to the limited preservation of articulated specimens, which are predominantly known from deposits exhibiting exceptional fossil preservation (*Konservat-Lagerstätten*) (Cawley & Kriwet, 2024; Kriwet, 2005; Poyato-Ariza, 2003). Much of their fossil record consists of isolated teeth and tooth-bearing jaw elements, which provide valuable information on their geographic distribution, diversity, and feeding adaptations (Hornung et al., 2021).

Even well-preserved specimens may offer challenges for character coding, because artifacts such as skeletal compression or the superposition of anatomical structures are common in Pycnodontiformes. For instance, the occlusal surfaces of the vomerine and prearticular dentitions may be obscured, hindering the observation of characters related to tooth arrangement and morphology in laterally compressed fossils. Other phylogenetically informative structures, including contour scales, modified cloacal scales, and elements of the caudal endoskeleton, may also be incompletely preserved or obscured by overlapping skeletal structures (Cawley & Kriwet, 2018; Poyato-Ariza, 2020; Poyato-Ariza & Wenz, 2002; Stinnesbeck et al., 2019). These preservational limitations pose significant challenges to the identification and coding of phylogenetic morphological characters, potentially affecting the reconstruction of evolutionary relationships within Pycnodontiformes. Nevertheless, successive phylogenetic studies have contributed substantially to our understanding of its evolutionary history, including the recognition of previously unrecognized clades (Capasso et al., 2026). Most of these have relied on maximum parsimony, whereas Bayesian inference has only recently been applied to the group (Cawley et al., 2026). In this study, we review and revise the morphological character matrix of Pycnodontiformes and conduct a Bayesian phylogenetic analysis to reassess relationships within the order. By doing so, we aim to contribute to the ongoing discussion of pycnodontiform systematics and provide a refined phylogenetic framework for future studies. On top of this phylogenetic hypothesis, we extend our analysis using Bayesian divergence time estimation in order to place the phylogeny in an explicit temporal context. This approach works by separating evolutionary distance in branch lengths into evolutionary rate and absolute time using a clock model on the evolutionary rates and calibration densities or times from terminals to inform node ages. Here we provide a temporal framework of pycnodontiform evolution and discuss its evolutionary dynamics by exploring evolutionary rates across the phylogeny.

## MATERIALS AND METHODS

### Taxon sampling and dataset

The phylogenetic dataset comprises 42 taxa (Table S1) and 107 morphological characters. Specimens of *Iemanja palma* and *Neoproscinetes penalvai* housed in the Museu Plácido Cidade Nuvens collection (MPSC P) were examined directly. Additional taxa were examined using high-resolution photographs provided by collection curators, including *Pycnodus apodus*, *Palaeobalistum orbiculatum*, *Iemanja palma*, *Paranursallia gutturosum*, *Akromystax tilmachiton*, *Stemmatodus rhombus*, *Ocloedus subdiscus*, *Brembodus ridens*, *Gibbodon cenensis*, *Oropycnodus ponsorti*, *Coelodus saturnus*, *Scalacurvichthys naishi*, *Sylvienodus laveirensis*, “*Proscinetes*” *radiatus*, and *Tepexichthys aranguthyorum*.

The morphological character matrix was based on the dataset published by Ebert (2026a), in the redescription of *Macromesodon* and *Apomesodon*, with a few modifications based on our observations and commentaries made in previous studies (Ebert, 2026b; Poyato-Ariza, 2020; Poyato-Ariza & Wenz, 2002). Characters applicable exclusively to Coccodontoidea were excluded, as members of this clade were not included in the present analysis.

The revised matrix was assembled and edited in Mesquite (Maddison & Maddison, 2026) and subsequently exported in .nexus format.

### Institutional Abbreviations

CAM-SM, Sedgwick Museum of Earth Sciences, University of Cambridge, Cambridge, U.K.; IGM, Instituto de Geología, Universidad Nacional Autónoma de México, Ciudad Universitaria, Coyoacán Mexico City, Mexico; LNEG, Museu de Geologia, Laboratório Nacional de Energia e Geologia, Lisbon, Portugal; MCSNB, Museo Civico di Storia Naturale di Bergamo, Bergamo, Lombardy, Italy; MCSNBS, Museo Civico di Scienze Naturali, Brescia, Lombardy, Italy. MPSC, Museu Plácido Cidade Nuvens, Santana do Cariri, Ceará, Brazil; MNHN, National Museum of Natural History, Paris, France; NHMW, Natural History Museum Vienna, Vienna, Austria; SMNK, Staatliches Museum für Naturkunde Karlsruhe, Karlsruhe, Baden-Württemberg, Germany.

### Character revision and anatomical terminology

The revision of morphological characters focused particularly on the caudal skeleton, including the identification and differentiation of hypochordal elements and the morphology of principal caudal-fin rays. New characters were defined to describe morphological variation observed in these structures.

Previous studies have highlighted difficulties in distinguishing hypurals from the haemal arches in pycnodontiforms, particularly because the boundaries between these elements are not always clearly identifiable (Lambers, 1991; Nursall, 1999; Poyato-Ariza & Wenz, 2002). Nevertheless, distinguishing these structures is necessary for establishing anatomical correspondence and assessing primary homology across taxa. Accordingly, we reassessed the identification of hypochordal elements using comparative anatomical criteria established in previous studies (Arratia, 2008; Arratia & Schultze, 1986, 1992; Schultze & Arratia, 1988).

Previous studies also have recognized variation in the identification of the rays forming the dorsal and ventral leading margins of the caudal fin, depending on whether the outermost principal rays or the first and last segmented and branched principal rays are considered (Arratia, 2008). This distinction was considered when reassessing the corresponding morphological characters and coding the observed conditions.

In all examined pycnodontiform specimens with sufficiently preserved caudal endoskeletons, we identified a distinctive hypural characterized by an anteroventrally directed proximal process (identified as the 7th Hypural in Fig. 1). This element was used as a consistent anatomical reference for numbering the hypurals in our dataset. Specifically, hypural counts were established relative to the element supporting the last principal caudal-fin ray, excluding the more dorsally positioned hypurals from the count. These dorsal elements are generally smaller and frequently incompletely preserved, making their identification and enumeration difficult.

**Fig. 1.**
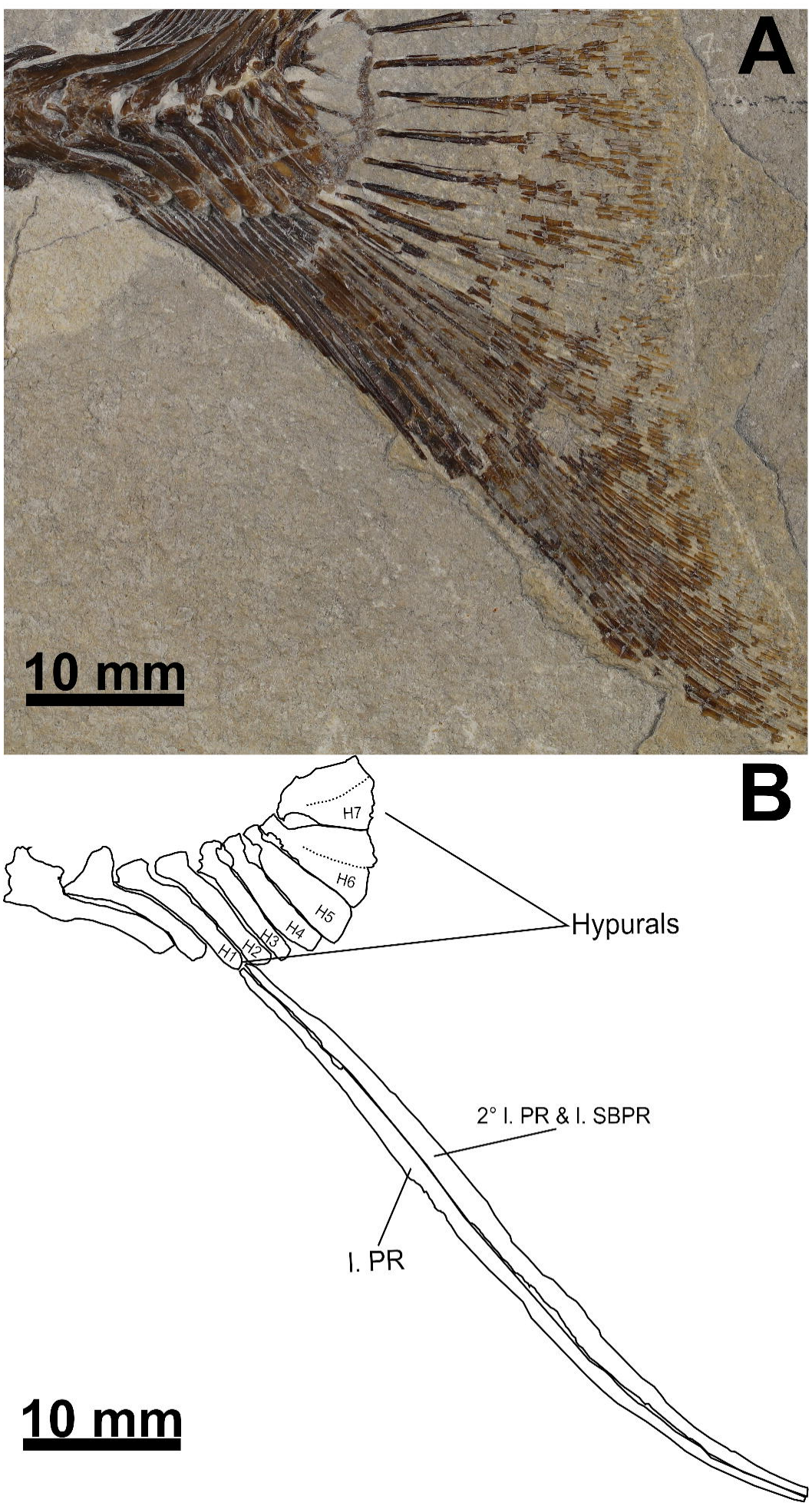
**A**, caudal skeleton of *Pycnodus apodus* (MNHN.BOL.95). **B**, schematic drawing showcasing the hypurals, haemal arches, and principal fin rays. H1-7, hypurals 1 to 7. l. PR, last principal fin ray. 2° l. PR & l. SBPR, second last principal fin ray and last segmented-and-branched principal fin ray. Scale bar = 10 mm.

Morphological variation was also observed in this reference hypural and in adjacent hypochordal elements. These differences were incorporated into the revised matrix as additional phylogenetic characters.

Osteological terminology follows Poyato-Ariza & Wenz (2002), except for the caudal skeleton, for which we adopt a modified version of Arratia (2008).

### Phylogenetic analyses

Two Bayesian phylogenetic analyses (Yang & Rannala, 1997) were used to evaluate the influence of character partitioning on the inferred relationships among Pycnodontiformes. Both employed the same morphological dataset but differed in their partitioning schemes. In the first analysis, all morphological characters were assigned to a single partition. In the second one, characters were distributed among nine anatomical partitions: (1) general morphology; (2) skull; (3) dentition and oral region; (4) axial skeleton; (5) caudal endoskeleton; (6) girdles and fins; (7) scales; (8) contour scales; and (9) cloacal region. These partitions were defined according to the anatomical divisions traditionally employed in morphological studies of Pycnodontiformes (Poyato-Ariza & Wenz, 2002).

Phylogenetic inference was performed in MrBayes v3.2.7 (Ronquist et al., 2012) with parallelism enabled (Altekar et al., 2004). The Mk model (Lewis, 2001) was used as the morphological substitution model. Posterior distributions were sampled using Parallel-tempering Metropolis-Hastings Markov Chain Monte Carlo (MCMC) (Hastings, 1970; Metropolis et al., 1953)l. (Altekar et al., 2004). For each partitioning scheme, four independent runs were conducted, each comprising four chains (one cold and three heated), for 30,000,000 generations, sampling every 1,000 generations. Posterior distributions were summarized after applying a 25% burn-in and combining the remaining four analyses.

We assessed inter-chain parameter convergence using the potential scale reduction factor (PSRF), which approached 1.0 for all parameters. Intra-chain parameter convergence was assessed using the bulk effective sample size (ESS), which was >3000 for all parameters (well above a strict cut-off value of 1000). The average standard deviation of split frequencies (ASDSF) was used to assess topological convergence, which reached 0.008 at the end of the analysis, below the cut-off value of 0.01. The posterior tree distribution was summarized using a majority-rule consensus tree with average branch lengths. Branch support values are posterior probabilities summarized from the posterior tree distribution.

### Divergence time estimation

In standard phylogenetic inference, branch lengths are evolutionary distances measured in expected number of substitutions per site, and these represent a combination of evolutionary rate and time, which are said to be statistically unidentifiable from the original distance (Nascimento et al., 2017). Divergence time estimation works by using a clock model on the evolutionary rates and calibration densities on the times, thus allowing identifiability of rates and times. Here we call evolutionary rate as morphological rate throughout because of the nature of our dataset. Divergence time estimation with tip calibration was carried out in MrBayes using a script modified from Ballen et al. (2026) using the posterior tree distribution obtained from the partitioned analysis. Model terminology follows Ballen and Reinales (2025). A maximum clade credibility (MCC) tree was first generated using TreeAnnotator (Drummond & Rambaut, 2007) and the phyx package (Brown et al., 2017).

We used the ‘calibrate’ directive and the partitioned analysis MCC tree as a fixed topology. Calibration priors were set for all tips except *P. senegalus* and *Huso huso*, for which ages were fixed to the present because they are extant species. We obtained occurrence data (see Table S2) from the Paleobiology Database (Uhen et al., 2023). We used uniform distributions bounded by the oldest and youngest occurrences of each species. The root prior was set to a uniform distribution spanning the whole Permian, as the oldest outgroup member (*Pteronisculus cicatrosus*) appears in the fossil record during the Lower Triassic.

We again set the substitution model to the Lewis Mk model with invariant sites and Gamma rates for all partitions. We set the clock model to the Independent Gamma Rate (IGR) model (Drummond et al., 2006; Lepage et al., 2008), which draws an independent rate value for each branch from a Gamma distribution. We set the prior on the clock rate parameter to Exponential(*λ* = 5) and the Gamma variance to Exponential(*λ* = 2).

The tree process used was the Fossilized Birth-Death (FBD) model (Stadler, 2010; Zhang et al., 2015), whereas the prior on relative extinction rate was set to Uniform(0,1), and the prior on relative fossilization rate to Uniform(0,1). The probability of sampling extant lineages was fixed to 0.05.

The parallel-tempering MCMC sampling consisted of a single run with eight independent chains (one cold and seven heated) for 10 million generations, sampling every 1,000 generations. The first 10% of samples were discarded as burn-in, and the remaining posterior samples were used to summarize the divergence time estimates.

All the analyses were run on a server using up to 16 threads.

## RESULTS

### Bayesian phylogenetic analyses

The unpartitioned and anatomically partitioned Bayesian analyses recovered largely congruent phylogenetic topologies, with several major clades consistently recovered under both partitioning schemes (Fig. 2). Nevertheless, posterior probabilities varied between analyses, particularly for some internal relationships within Pycnodontidae.

**Fig. 2.**
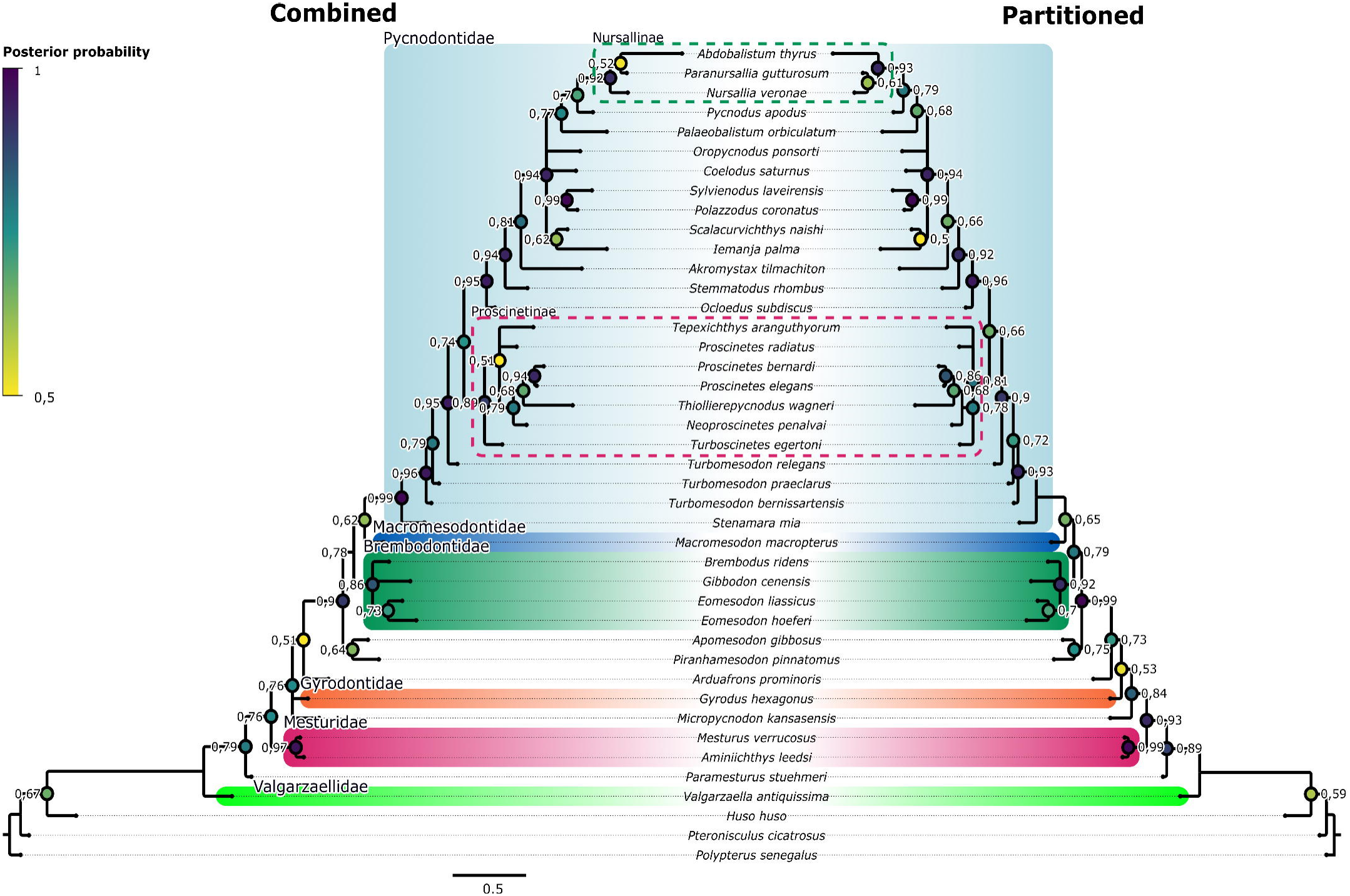
Phylogenetic trees of Pycnodontiformes inferred using Bayesian inference, showing the recovered families (solid boxes) and subfamilies (dashed boxes), with node support expressed as posterior probabilities. The unpartitioned or combined analysis is shown on the left, and the anatomically partitioned analysis on the right. Node symbols represent posterior probability colored on the 0.5 to 1.0 scale, and the concrete values are also presented on each node. Branch lengths are in units of expected number of substitutions per site, and the scale at the bottom represents 0.5 in that unit. Tree plots were exported from FigTree (https://github.com/rambaut/figtree) and manually edited in Inkscape.

Both analyses recovered the families Mesturidae, Brembodontidae, and Pycnodontidae with relatively high posterior probabilities. Most remaining nodes also received relatively high support (PP > 0.75), whereas nodes recovered exclusively in one of the two analyses generally showed lower support (PP < 0.60).

Within Proscinetinae, sensu Ebert (2026b), *Proscinetes bernardi* and *P. elegans* formed a well-supported clade (PP = 0.94 and 0.86 in the combined and partitioned analyses, respectively). Notably, *Pollazzodus coronatus* and *Sylvienodus laveirensis* formed a strongly supported clade in both analyses (PP = 0.99).

Differences between the two partitioning schemes were particularly evident within Nursallinae. In the unpartitioned analysis, *Abdobalistum thyrus* and *Paranursallia gutturosum* were recovered as sister taxa, although with low posterior support (PP = 0.52), whereas *Nursallia veronae* was recovered as their sister taxon. In the partitioned analysis, *A. thyrus* was instead recovered as the sister taxon to *N. veronae*, with considerably higher support (PP = 0.93), while *P. gutturosum* occupied the sister position to this pair.

### Divergence times and rates of morphological evolution

The time-tree based on the partitioned analysis places the deepest inferred divergences among the sampled lineages near the Permian-Triassic boundary, preceding the earliest unambiguous fossil occurrences of the group (Fig. 3). The sampled lineages extend through the Mesozoic and into the Eocene, with the youngest fossil representatives belonging to Pycnodontidae.

**Fig. 3.**
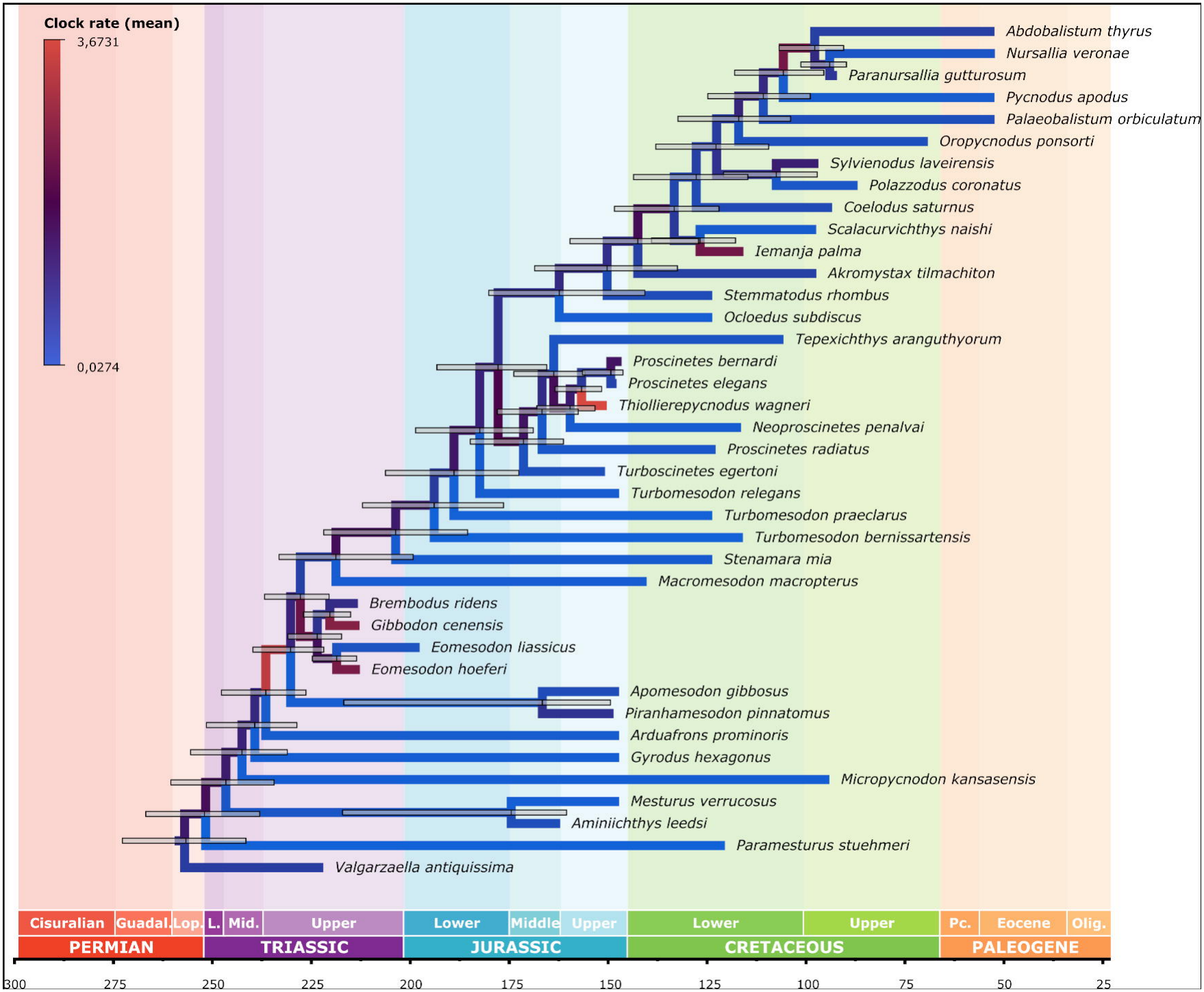
Time-tree phylogeny of Pycnodontiformes showing variation in estimated rates of morphological evolution across branches. Branch colors represent evolutionary rates, with warmer colors indicating higher rates and cooler colors indicating lower rates. Outgroup terminals were removed to improve visualization. The tree plot was exported from FigTree and manually edited in Inkscape.

The divergence time estimation analysis revealed variation in estimated mean rates of morphological evolution across the phylogeny. In general, terminal branches exhibited comparatively low rates, whereas several internal branches, particularly those subtending terminal lineages, showed higher estimated rates. Exceptions to this pattern were observed along branches associated with the upper Triassic Brembodontidae, including those leading to *Gibbodon cenensis* and *Eomesodon hoeferi*, and in parts of the upper Jurassic subfamily Proscinetinae, particularly along branches subtending *Proscinetes bernardi* and *Thiollierepycnodus wagneri*. Additional instances of relatively elevated terminal rates were observed in some Cretaceous pycnodontid lineages, including *Iemanja palma* and *Sylvienodus laveirensis*.

## DISCUSSION

Our Bayesian analyses recovered several well-supported clades, while also highlighting persistent uncertainties in the relationships among particular taxa. The broadly congruent topologies obtained under the unpartitioned and anatomically partitioned approaches suggest that the main phylogenetic relationships are relatively stable across the partitioning schemes examined. Nevertheless, differences in PP and the persistence of poorly resolved nodes indicate that some relationships remain sensitive to the available morphological evidence. These differences are specifically evident within Pycnodontidae, where several taxa occupy poorly resolved positions despite strong support for some internal clades.

Character partitioning did not influence the phylogeny uniformly. While some relationships exhibited increased posterior support under the partitioned approach, others showed reduced support or alternative arrangements. This pattern is particularly evident within Nursallinae, whose PP decreased from 0.92 in the unpartitioned analysis to 0.61 in the partitioned analysis. Furthermore, the relationships among Nursallinae, Proscinetinae, and non-Pycnodontidae differed between the two analyses. The combined analysis recovered *Paranursallia gutturosum* and *Abdobalistum thyrus* as a monophyletic group with *Nursallia veronae* as their sister taxon; *Turboscinetes egertoni* as sister group of all other Proscinetinae; and *Micropycnodon kansasensis*, *Gyrodus hexagonus*, and the group with Brembodontidae, Macromesodontidae, and Pycnodontidae in a polytomy. Whereas the partitioned analysis recovered *Paranursallia gutturosum* and *Nursallia veronae* as a monophyletic group with *Abdobalistum thyrus* as their sister taxon; *Turboscinetes egertoni* in a polytomy with the other members of Proscinetinae; and *Micropycnodon kansasensis* as sister taxon of the group formed by *Gyrodus hexagonus* and the bigger group cited above. Conversely, other clades, including Mesturidae and Brembodontidae, retained high PP under both approaches.

Comparison with previous phylogenetic hypotheses, particularly those proposed by Ebert (Ebert, 2026a), reveals several differences in the inferred relationships within Pycnodontidae. One of the most striking is the non-monophyly of the traditionally recognized tribe Picnodontini, comprising *Oropycnodus* and *Pycnodus*. In both analyses, *Pycnodus apodus* was recovered as a sister taxon to *Nursallinae,* whereas *Oropycnodus* occupied a separate, less resolved position among pycnodontids. This arrangement raises questions regarding the morphological characters traditionally used to support the close relationship between these genera. Other features, such as the degree of endocranial exposure, remain difficult to assess consistently across taxa because of preservation and differences in anatomical interpretation. Conversely, the placement of *P. apodus* as the sister taxon to Nursallinae may contribute to their recovered association. Nevertheless, the absence of Pycnodontini from the present consensus trees does not invalidate its monophyly. A detailed reassessment of the characters supporting these alternative arrangements, ideally including explicit character mapping and sensitivity analyses, is necessary to evaluate their phylogenetic significance.

Another important difference concerns the placement of *Palaeobalistum orbiculatum*. In the phylogenetic hypothesis presented by Ebert (2026a), this species occupied a comparatively basal position relative to most other pycnodontids. In contrast, our analyses consistently recovered *P. orbiculatum* as the sister taxon to the clade comprising *Pycnodus apodus* and Nursallinae. This result is interesting because *Palaeobalistum* exhibits a combination of morphological conditions previously interpreted as plesiomorphic, including extensive ossification of the body scales, and features potentially consistent with a more derived position within Pycnodontidae, such as aspects of infraorbital morphology (pers. obs.) (Kriwet, 2005; Poyato-Ariza & Wenz, 2002).

The stratigraphic occurrence of *P. orbiculatum* provides additional insight for evaluating these alternative hypotheses. The species is known from the lower Eocene deposits of Monte Bolca, where it co-occurs with other pycnodontiforms, including *Pycnodus apodus* (Bannikov, 2014). Under hypotheses placing *Palaeobalistum* close to the base of Pycnodontiformes, its occurrence in the Eocene would imply the persistence of a comparatively early-diverging lineage alongside more derived representatives of the order. Our results instead place *Palaeobalistum* within Pycnodontidae, in agreement with previous hypotheses proposing a more derived position for this taxon (Machado & Brito, 2006; Poyato-Ariza & Wenz, 2002; Poyato-Ariza, 2020).

Within Proscinetinae, our analyses recovered *Tepexichthys aranguthyorum* as a member of the subfamily, consistent with the hypothesis proposed by Poyato-Ariza and Wenz (2004). This placement differs from more recent phylogenetic studies that recovered *Tepexichthys* closer to upper Cretaceous and Paleocene representatives of Pycnodontidae (Ebert, 2019, 2026a, 2026b; Kölbl-Ebert et al., 2018; Poyato-Ariza, 2020). The alternative positions proposed for this genus indicate that its phylogenetic affinities remain uncertain, particularly regarding the morphological characters supporting its association with

Proscinetinae. Within the subfamily, *Proscinetes elegans* and *P. bernardi* formed a consistently supported clade, with PP of 94% and 86% in the unpartitioned and partitioned analyses, respectively. However, other internal relationships, particularly those involving *Neoproscinetes penalvai*, *Thiollierepycnodus wagneri*, “*Proscinetes” radiatus*, and *Turboscinetes egertoni*, exhibited variable support. The comparatively limited support for some deeper relationships within Proscinetinae implies that additional anatomical information and further evaluation of character homologies are necessary to clarify the evolutionary relationships among these taxa.

Regarding *Turbomesodon*, although previous studies have recovered alternative arrangements among the species assigned to this genus, its monophyly has remained problematic (Ebert, 2026a; Poyato-Ariza & Wenz, 2004). In our analyses, *Turbomesodon bernissartensis*, *T. praeclarus*, and *T. relegans* were recovered as successive branches outside Proscinetinae, rather than forming a monophyletic group. This arrangement reinforces the need to reassess the morphological characters used to delimit *Turbomesodon* and distinguish its species from other closely related pycnodontids.

Outside Pycnodontidae, the position of *Micropycnodon kansasensis* represents another departure from some previously proposed phylogenetic hypotheses. Earlier studies recovered *Micropycnodon* within Mesturidae (Kölbl-Ebert et al., 2018; Poyato-Ariza & Wenz, 2002), whereas both of our analyses placed it outside the clade comprising *Mesturus verrucosus* and *Aminichthys leedsi*. This result implies that the characters previously supporting its assignment to Mesturidae may also warrant reassessment. The recent revision of Mesturidae by Ebert (2026b) did not include *Micropycnodon* in its phylogenetic analyses, leaving its position untested within that framework. Consequently, our results provide an alternative hypothesis for its systematic affinities, but additional anatomical comparisons are necessary to evaluate whether its similarities with Mesturidae reflect shared derived characters or more widely distributed morphological conditions.

An important aspect of the present study is the reassessment of morphological characters, particularly the identification of hypochordal elements and the morphology of principal caudal-fin rays. Previous studies have emphasized the difficulties involved in distinguishing hypurals from haemal spines of preural vertebrae in Pycnodontiformes, as well as the challenges associated with establishing homologies among these structures (Lambers, 1991; Poyato-Ariza & Wenz, 2002). By revisiting these anatomical distinctions and incorporating additional characters describing variation in the hypural complex and caudal-fin rays, the present study provides an updated morphological framework for assessing relationships within the order.

These new reassessments are necessary to evaluate homologous structures. This new approach permits looking into some similarities in them, like the fact that they shared one hypural with the anterior portion pointing down. The hypural to which the last principal fin ray is attached is usually visible in specimens with good preservation. The presence of these two hypurals along the lineage indicates their homologies, enabling their counting and the evaluation of morphological differences in their structures.

The question about the way the first and last principal fin rays form the ventral and dorsal margins, respectively, of the caudal fin is already mentioned by Arratia (2008), but never incorporated and codified in phylogenetic studies. The differentiation between their principal fin rays was also observed in this analysis and also codified.

The time-tree also provides insights into the temporal distribution of evolutionary divergences and the heterogeneity of morphological evolutionary rates within Pycnodontiformes. The estimated basal divergences extend close to the Permian–Triassic boundary, preceding the earliest unambiguous fossil occurrences of the order in the Norian (upper Triassic). This indicates an earlier evolutionary history than currently documented by the fossil record. Such a scenario would imply an interval of approximately 20–30 million years of evolutionary history preceding the earliest unequivocal fossils. However, these estimates must be interpreted cautiously because they are influenced by the calibration priors, including the Permian age constraint imposed on the root. Alternative calibration strategies may affect the estimated timing.

The divergence time estimation analysis revealed considerable variation in estimated mean rates of morphological evolution across the phylogeny. Most terminal branches exhibited relatively low rates, whereas several internal branches showed higher rates, particularly those preceding the diversification of terminal lineages. This pattern raises the possibility that pycnodontiform evolution was characterized by episodes of accelerated morphological change, potentially associated with environmental transformations and the emergence of new ecological opportunities. Such episodes may have promoted morphological diversification in particular lineages, followed by comparatively lower rates of character evolution. However, this interpretation remains preliminary, as the present analysis does not directly establish an association between changes in evolutionary rates and environmental events. Furthermore, the inferred pattern implies the influence of the selection and distribution of morphological characters. Testing this hypothesis will therefore require analyses incorporating additional and independently assembled morphological character datasets, together with alternative evolutionary models and comparisons with paleoenvironmental records, to determine whether the observed rate heterogeneity represents a consistent feature of pycnodontiform evolutionary history.

Overall, our results highlight both the progress achieved in reconstructing pycnodontiform relationships and the limitations that continue to affect their resolution. The repeated recovery of several major clades across different partitioning schemes indicates that some aspects of the phylogenetic structure are consistently supported by the available morphological evidence. Conversely, the alternative positions of taxa such as *Palaeobalistum*, *Tepexichthys*, *Micropycnodon*, and *Turbomesodon*, together with poorly resolved relationships within Pycnodontidae, demonstrate the continued need for detailed anatomical reassessment. Future studies should prioritize the examination of phylogenetically informative structures, particularly those affected by preservation or uncertain homology, and evaluate the influence of alternative character definitions, taxon sampling strategies, and evolutionary models. Integrating these approaches will be essential for improving our understanding of the systematics and morphological evolution of this diverse and long-lived lineage of actinopterygians.

## CONCLUSIONS

Our study provides a reassessment of pycnodontiform evolutionary relationships through the revision of morphological characters and the application of Bayesian phylogenetic inference under alternative partitioning schemes. Both analyses recovered broadly congruent topologies, with strong support for major clades, including Mesturidae, Brembodontidae, and Pycnodontidae. Nevertheless, differences in posterior probabilities and the persistence of poorly resolved relationships, particularly within Pycnodontidae, indicate that several aspects of the group’s internal phylogeny remain uncertain.

Our results also provide alternative hypotheses for the systematic positions of several taxa: The traditional clade Pycnodontini (*Oropycnodus* + *Pycnodus*) was not recovered; *Palaeobalistum orbiculatum* was consistently placed as the sister taxon to the clade comprising *Pycnodus apodus* and Nursallinae; *Tepexichthys aranguthyorum* was recovered within Proscinetinae; *Turbomesodon* was found to be paraphyletic; *Micropycnodon kansasensis* was consistently recovered outside Mesturidae.

Divergence time estimation proposes that the evolutionary history of Pycnodontiformes may extend back to the Permian–Triassic boundary, preceding their earliest unequivocal fossil occurrences. Furthermore, the heterogeneous rates of morphological evolution recovered across the phylogeny raise the possibility of episodes of accelerated morphological change during the diversification of particular lineages, potentially associated with environmental transformations and ecological opportunities. However, these interpretations remain to be tested.

Overall, our findings demonstrate the value of combining detailed morphological reassessment with Bayesian approaches to investigate the evolutionary history of Pycnodontiformes. Future studies should incorporate broader anatomical sampling, refined character homologies, and integrate Bayesian tip-calibration approaches to better constrain the timing of pycnodontiform radiations within Neopterygii.

## ACKNOWLEDGEMENTS

We thank the Laboratório de Biologia e Genética de Peixes da UNESP de Botucatu for providing access to computational infrastructure necessary to complete this project. Thanks to B. Holgado (Museu Plácido Cidade Nuvens, MPSC) for his assistance with Mesquite. We are also grateful to A. Aiello (Museo Civico di Storia Naturale di Bergamo, MCSNB, Italy); J. Sequeira and R. Dias (Museu de Geologia, Laboratório Nacional de Energia e Geologia, LNEG, Lisbon, Portugal); V. A. Romero Mayén and J. Alvarado (Instituto de Geología, Universidad Nacional Autónoma de México, IGM, Ciudad Universitaria, Mexico); M. Riley (Sedgwick Museum of Earth Sciences, University of Cambridge, CAM-SM, UK); J. Kimmig and M. Vielsäcker (Staatliches Museum für Naturkunde Karlsruhe, SMNK, Germany); V. Dupret and A. Pradel (National Museum of Natural History, MNHN, Paris, France); U. Göhlich and A. Schumacher (Natural History Museum Vienna, NHMW, Austria) Lucas Estevam Mendes (MPSC) for kindly providing photographs of specimens examined in this study. Thanks to P. Schirolli (Museo Civico di Scienze Naturali, MCSNBS, Brescia, Italia) for sharing important bibliography. Thanks to H. Zaher for sharing contacts for obtaining specimen images. This study was funded by the Coordenação de Aperfeiçoamento de Pessoal de Nível Superior -Brasil (CAPES) -Finance Code 88887.272048/2026-00 (V.P.G.C.). The authors would also like to thank the Conselho Nacional de Desenvolvimento Científico e Tecnológico (CNPq) (Research Productivity Grant PQ 303719/2025-7 to A.M.G and Masters Scholarship 135699/2026-6 to H.L.R.), the Fundação Norte-Rio-Grandense de Pesquisa e Cultura (FUNPEC-UFRB; T.A.), and the Fundação de Amparo à Pesquisa do Estado de São Paulo (FAPESP; #23/07838-1 to G.A.B.).

## DATA AVAILABILITY STATEMENT

All data, scripts and results of both Bayesian phylogenetic inference as well as divergence-time estimation is hosted in a GitHub repository (https://github.com/henrieger/pycnodontiformes) and deposited in Zenodo (DOI: 10.5281/zenodo.24516341). Morphological data matrices can also be found in MorphoBank (https://www.morphobank.org/permalink/?P6628).

## SUPPLEMENTARY FILES

Supplementary File 1.docx: Table showing the species analyzed and type of study. Supplementary File 2.docx: Table of chronological data of the extinct species.

